# Convergent cell-type loss reveals a decoupling of morphological and molecular cell identity in the brown alga *Ectocarpus*

**DOI:** 10.64898/2026.11.30.770405

**Authors:** Rafael António, Olivier Godfroy, Sebastien Colin, Katharina Hipp, Agnes Henschen, Min Zheng, Rita A. Batista, Susana M. Coelho

**Affiliations:** Department of Algal Development and Evolution, Max Planck Institute for Biology Tübingen, 72076 Tübingen, Germany; Integrative Biology of Marine Models Laboratory, Sorbonne Université, CNRS, Station Biologique de Roscoff, Roscoff 29680, France; BioOptics Facility, Max Planck Institute for Biology, Max-Planck-Ring 5, 72076 Tübingen, Germany; Electron Microscopy Facility, Max Planck Institute for Biology, Max-Planck-Ring 5, 72076 Tübingen, Germany

## Abstract

How cell identities are established and integrated into multicellular body plans remains poorly understood outside classical model organisms. Here, we investigated the relationship between cell morphology, developmental identity and transcriptional programmes in the brown alga *Ectocarpus*, a representative of an independently evolved complex multicellular lineage. Using a forward genetic screen, we isolated four mutants with simplified body plans characterised by the loss of the basal attachment system. These mutants exhibited common defects in germination polarity, microtubule organisation, Golgi morphology and cell wall structure, reinforcing the importance of subcellular organisation during the first cell division in cell identity specification. Despite their developmental defects, all four mutants retained asexual reproductive capacity but failed to complete the sexual life cycle. Moreover, the presence of cells with basal-like morphology was not always associated with the formation of a functional attachment system. Transcriptomic and co-expression network analyses revealed that convergent morphological phenotypes were associated with largely distinct transcriptional programmes, with limited molecular convergence involving, notably, genes encoding proteins with virus-derived domains. Despite the marked simplification of their body plans, none of the mutants lost multicellularity or morphological cell differentiation. Together, our findings indicate that cell morphology, developmental function and transcriptional state are not strictly coupled in brown algae, and raise questions about the developmental constraints on the simplification of established multicellular body plans.

## Introduction

The evolution of complex multicellularity required the emergence of mechanisms that generate and maintain distinct cell identities and coordinate their organisation into functional body plans. Understanding how these processes operate across independently evolved multicellular lineages is essential for identifying both shared and lineage-specific principles of development. Brown algae represent an independent origin of complex multicellularity, with a remarkable diversity of body plans ranging from simple filaments to elaborate parenchymatous thalli **(Bringloe et al., 2020; Charrier et al., 2012; Choi et al., 2024; Cock et al., 2010)**. Therefore, they provide a valuable comparative system for investigating how cell identities are specified and integrated during multicellular development **(Batista et al., 2024)**.

Cell types have traditionally been defined by their morphological, positional, and functional characteristics. More recently, molecular approaches, particularly single-cell and spatial transcriptomics, have revealed substantial heterogeneity among cells that appear morphologically similar, raising fundamental questions about the relationship between morphological and molecular definitions of cell identity **(Sebé-Pedrós et al., 2025; Zeng, 2022)**. In brown algae, cell identity has been characterised primarily through morphological and functional observations, and the molecular programs underlying distinct cell identities remain poorly understood. Recent comparative transcriptomic analyses spanning the complete life cycles of 14 brown algal species and a simple multicellular outgroup species have revealed extensive divergence in developmental gene expression programs, even between morphologically similar structures **(Lotharukpong et al., 2026)**. These findings suggest that morphological similarity does not necessarily imply conservation of the underlying transcriptional programs. However, how these molecular differences relate to the establishment and maintenance of distinct cellular identities within a developing organism remains largely unexplored.

The filamentous brown alga *Ectocarpus* provides a particularly useful system for investigating these questions. Its relatively simple body plan, consisting of a limited number of morphologically distinguishable cell types, allows individual cell identities and their developmental relationships to be tracked throughout growth **(Fig. 1A) (Coelho et al., 2020)**. Despite this simplicity, *Ectocarpus* undergoes highly regulated developmental transitions, including the establishment of apical-basal polarity, the differentiation of distinct morphological cell types, and the development of reproductive structures **(Coelho et al., 2020)**, and previous genetic studies have demonstrated that early developmental events, particularly the establishment of polarity and the first cell division, are critical for organising the body axis and determining subsequent cell identities **(Godfroy et al., 2017; Godfroy et al., 2023)**. This is illustrated by two developmental mutants in *Ectocarpus*, *distag* (*dis*) and *baseless* (*bas*), where genetic perturbations simplify the body plan by disrupting basal cell identity. Both mutants fail to establish normal basal structures, resulting in the loss of the basal attachment system in sporophytes and rhizoids in gametophytes **(Batista et al., 2024; Godfroy et al., 2017; Godfroy et al., 2023)**. *DIS* encodes a tubulin-binding cofactor C domain-containing protein (TBCCd1) **(Godfroy et al., 2017)**, whereas *BAS* encodes a regulatory subunit of protein phosphatase 2A (PP2A) **(Godfroy et al., 2023)**. Their disruption is associated with defects in cytoskeletal organisation and Golgi dynamics, suggesting that subcellular organisation at first cell division contributes to the establishment of developmental polarity and cell identity. However, with so few mutants characterised, it remains unclear whether similar morphological defects arise through common developmental mechanisms or through perturbations of distinct cellular processes.

**Figure 1.**
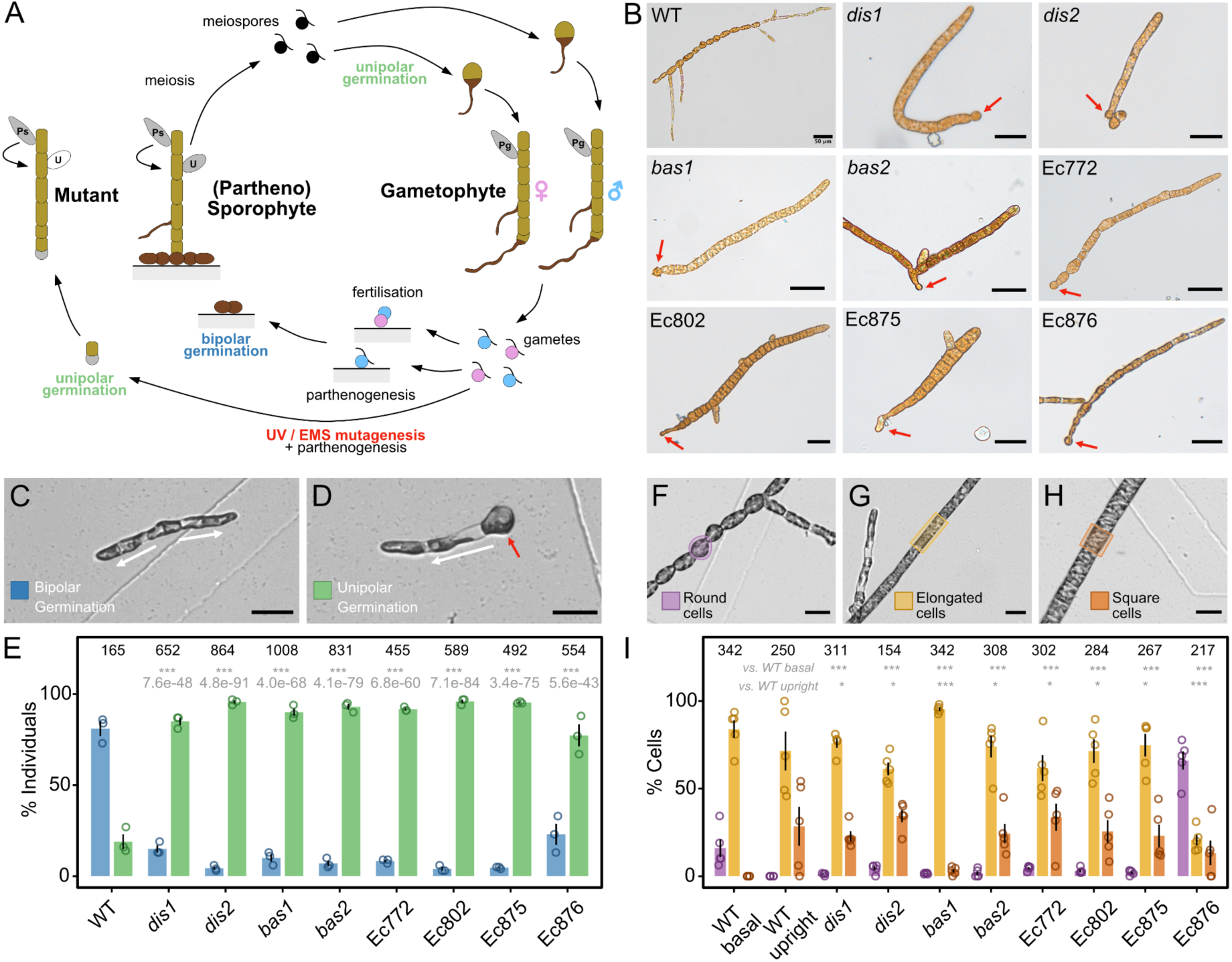
Morphological characterisation of mutagenized strains. **(A)** Schematic representation of the *Ectocarpus* life cycle, highlighting the mutagenesis approach employed in this study. Pg, plurilocular gametangia; Ps, plurilocular sporangia; U, unilocular sporangia. (**B**) Representative brightfield images of adult wild-type (WT), *dis1*, *dis2, bas1, bas2* and newly generated mutant parthenosporophytes. Red arrows indicate the undifferentiated, non-proliferative cell. Scale bar = 50 μm. **(C)** Bipolar germination, characteristic of WT parthenosporophytes, in which the first cell division is symmetric, giving rise to two daughter cells of the basal morphological cell type. Scale bar = 25 μm. **(D)** Unipolar germination, observed in mutant strains, in which one daughter cell remains undifferentiated and non-proliferative (red arrow), while the other develops into the main algal thallus. Scale bar = 25 μm. **(E)** Quantification of germination type in WT and mutant strains at 11 days after mitospore release (DAR). Each dot represents an independent biological replicate. Total number of counted spores is indicated above each genotype. Statistical differences in bipolar/unipolar germination ratios between mutants and WT were assessed using a Fisher’s exact test. P-values and significance levels are indicated in grey. **(F-H)** Morphological cell types scored in WT and mutant thalli at 24 DAR: **(F)** round cells, **(G)** elongated cells, **(H)** square cells. Scale bar = 25 μm. **(I)** Quantification of morphological cell type composition in WT basal, WT upright tissue and mutant strains, 24 DAR. Each dot represents a single independent individual, where all cells were measured and assigned to one of the three categories defined in (F-H). Total number of counted cells is indicated above each genotype. Statistical differences between mutants and WT basal or WT upright tissue were assessed using a Fisher’s exact test. P-values and significance levels are indicated in grey.

Developmental mutants with reduced morphological complexity offer a unique opportunity to address this question. By disrupting the formation or maintenance of particular cell identities, such mutants can reveal developmental dependencies that are difficult to distinguish in the wild-type organism **(Mayer et al., 1991; Nüsslein-Volhard and Wieschaus, 1980)**. Moreover, comparing independent mutants that converge on similar simplified body plans provides a means to investigate whether morphological similarity is accompanied by similar molecular states, or whether different molecular perturbations can produce comparable morphological outcomes **(Ahnert, 2017; Edelman and Gally, 2001; Mason et al., 2015)**. This approach is particularly relevant in *Ectocarpus*, where the limited number of morphologically distinguishable cell types makes it possible to directly relate early developmental defects to subsequent changes in body plan organisation **(Coelho et al., 2020)**.

Here, we used forward mutagenesis to identify four novel *Ectocarpus* mutants exhibiting simplified body plans and characterised their developmental, cellular and transcriptional phenotypes. We show that subcellular organisation changes in early developmental events, including the first cell division, are associated with changes in cell identity, and subsequent growth and reproduction. Despite their convergent morphological phenotypes, the mutants present distinct transcriptional signatures, revealing that similar developmental outcomes can arise through different molecular programs. Together, our findings establish simplified-body-plan mutants as a useful experimental framework to investigate the relationships between cell polarity, cell identity and multicellular organisation in brown algae, and highlight the importance of integrating morphological and molecular approaches to understand developmental diversity.

## Results

### A forward genetic screen identifies mutants with simplified body plans

To investigate the mechanisms underlying cell identity specification in *Ectocarpus*, we performed forward genetic screens using UV irradiation or ethyl methanesulfonate (EMS) mutagenesis of gametes released by haploid gametophytes of the wild-type (WT) strain Ec32 **(Table S1)**. In the absence of fertilization, these gametes develop parthenogenetically into haploid parthenosporophytes, allowing developmental phenotypes to be assessed directly following mutagenesis **(Coelho et al., 2012a; Godfroy et al., 2017; Godfroy et al., 2023) (Fig. 1A)**.

To investigate how cell identities are established and maintained during multicellular development, we sought mutants with simplified body plans. In WT *Ectocarpus*, the basal system consists of specialised cells that anchor the algal thallus to the substrate, fulfilling an attachment function analogous to that of roots in land plants. The upright structure develops from the basal system and bears reproductive structures **(Coelho et al., 2020) (Fig. 1A).** These include plurilocular sporangia, which produce mitospores that regenerate parthenosporophytes (asexual cycle), and unilocular sporangia, which produce meiospores that develop into gametophytes, thereby enabling the transition to the sexual phase of the life cycle. Because the basal system mediates attachment, we used loss of substrate attachment as a screening criterion to identify mutants potentially defective in basal cell identity specification.

We isolated four mutant strains (Ec772, Ec802, Ec875 and Ec876) that failed to attach to the substrate, suggesting defects in basal system development **(Fig. 1B; Table S1)**. This phenotype resembles that of the previously characterised *distag* (*dis1* and *dis2*) and *baseless* (*bas1* and *bas2*) mutants, which fail to establish normal basal cell identity **(Godfroy et al., 2017; Godfroy et al., 2023)**. Analysis of RNA-seq data revealed no mutations in the coding sequences of *DIS* and *BAS*, nor of *IMM* (IMMEDIATE UPRIGHT) which regulates the choice between gametophyte rhizoid and sporophyte basal identities **(Batista et al., 2024; Macaisne et al., 2017; Peters et al., 2008) (Fig. S1)**. Given their phenotypic similarities with the newly identified mutants, *dis* and *bas* mutant alleles were included as comparative references throughout the study. In WT parthenosporophytes, the first cell division establishes two daughter cells with basal identity, resulting in a bipolar germination pattern and the subsequent development of the basal system **(Coelho et al., 2020) (Fig. 1C)**. By contrast, gametophytes germinate unipolarly, with one daughter cell giving rise to a rhizoid-like attachment structure and the other developing into the upright filament **(Coelho et al., 2020) (Fig. 1D)**. All four newly isolated mutants exhibited germination patterns that differed significantly from WT parthenosporophytes, with most individuals germinating unipolarly, as previously reported for *dis* and *bas* mutants **(Fig. 1E) (Godfroy et al., 2017; Godfroy et al., 2023)**. Unipolar germination was frequently associated with a rounded undifferentiated and non-proliferative cell (**Fig. 1B, red arrow**), which we hypothesise reflects a failure to establish normal basal cell identity.

These early developmental defects were accompanied by changes in the morphological cell-type composition of mature thalli: in WT parthenosporophytes, the basal system is predominantly composed of round and elongated cells, whereas the upright system contains mainly square and elongated cells (**Fig. 1F–H**). Thus, elongated cells occur in both systems, while round and square cells are characteristic of the basal and upright systems, respectively. Because the basal and upright systems could not be reliably distinguished in most mutants, we quantified cell morphologies across the entire thallus and compared their relative proportions with those of WT basal and upright systems **(Fig. 1I)**. Round cells were rare in most mutant strains, and the overall cell-type composition of the mutants differed significantly from both WT systems. Notably, Ec802 exhibited a cell-type composition closest to that of the WT upright system, whereas Ec876 retained a relatively high proportion of round cells, exceeding that observed in the WT basal system. The latter observation is particularly striking since Ec876 exhibited predominantly unipolar germination, suggesting that early germination polarity and the subsequent establishment of morphological cell types are not strictly coupled.

In addition to these patterning defects, all four mutants exhibited significantly reduced thallus size compared with WT. Size differences were already apparent at the mitospore stage (**Fig. S2A**), before germination, and persisted throughout development, including in mature thalli 18 days after mitospore release (**Fig. S2B**). The four mutant thalli also contained fewer cells than WT, indicating that reduced cell proliferation contributes to their smaller size **(Fig. S2C)**. Together, these observations identify a set of novel developmental mutants characterised by altered germination polarity, changes in morphological cell-type composition and reduced growth. These mutants therefore provide an opportunity to investigate whether convergent morphological defects reflect similar alterations in cell identity or arise through distinct developmental and molecular changes.

### Loss of bipolar germination is accompanied by subcellular defects in Golgi, cell wall, and cytoskeletal architecture

Because the morphological defects described above were associated with altered germination patterns, we next examined subcellular organisation during early development. We used transmission electron microscopy (TEM) to investigate cellular ultrastructure at the 2- to 5-cell stage **(Fig. 2A–D)** and immunofluorescence microscopy to assess microtubule (MT) organisation during the first cell division **(Fig. 2E)**.

**Figure 2.**
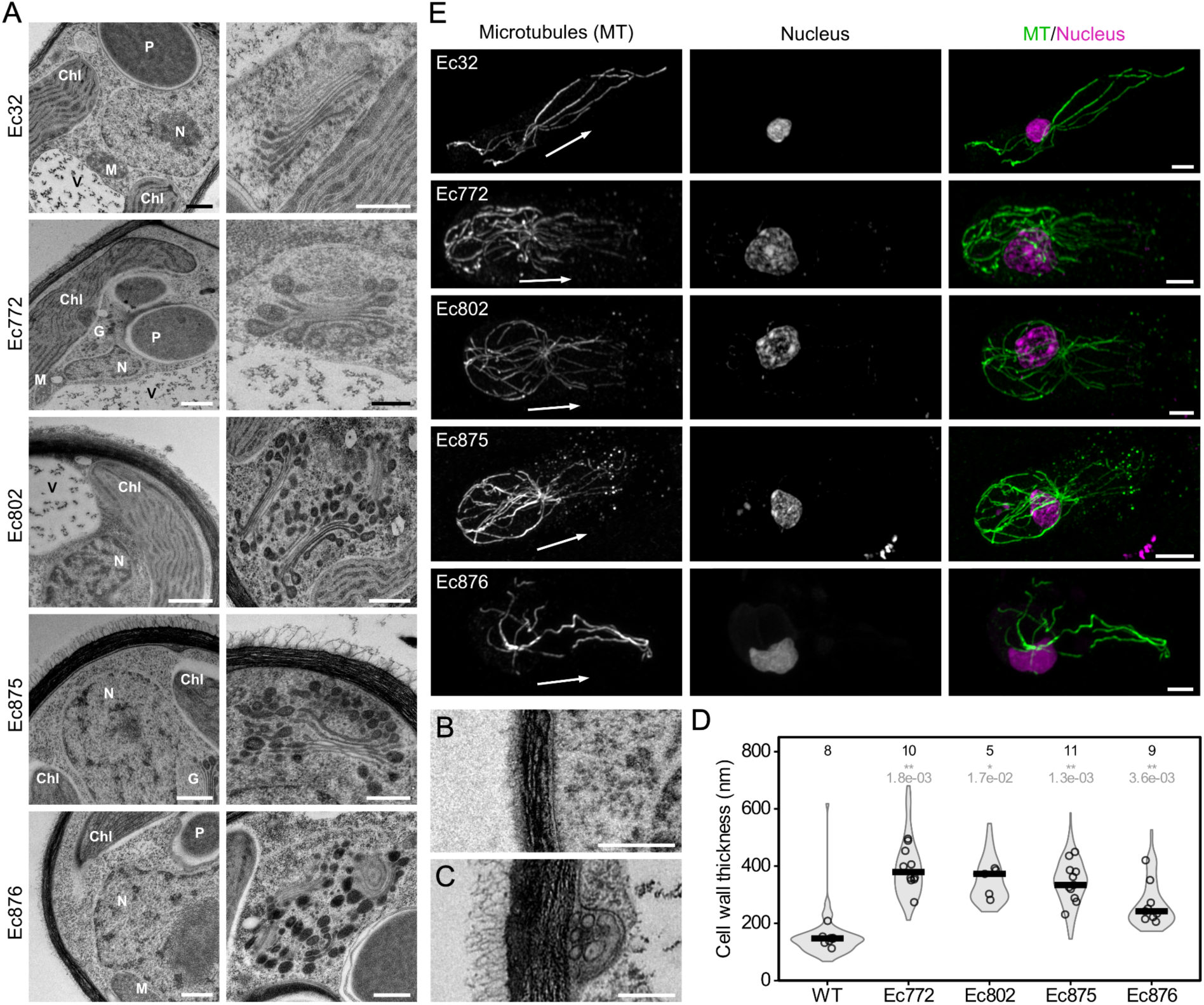
Subcellular characterisation of newly obtained mutant strains. **(A)** TEM micrographs of WT and mutant 2- to 5-cell stage parthenosporophytes, showing an overview of the cell and its main organelles (left column) and a detailed view of the Golgi apparatus (right column). Scale bars = 500 nm. P, pyrenoid; Chl, chloroplast; N, nucleus; M, mitochondrion; G, Golgi. **(B)** Detailed view of the cell wall in a WT cell. **(C)** Detailed view of the cell wall and associated vesicles in a cell of a mutant strain (Ec876). Scale bars = 250 nm. **(D)** Quantification of cell wall thickness in WT and mutant 2- to 5-cell stage parthenosporophytes. Numbers above each genotype indicate the number of measured cells. Statistical comparisons were performed between each mutant strain and the WT using two-sided Wilcoxon rank-sum tests. P-values and significance levels are indicated in grey. **(E)** Immunostaining of 1-cell stage parthenosporophytes immediately before first division, assessing microtubule (MT) organisation relative to the growth and division axis (white arrow). Microtubules are shown in green and nuclear staining (DAPI) in magenta. Scale bar = 4 μm.

TEM analysis revealed no obvious differences in the size or morphology of nuclei, chloroplasts, pyrenoids or mitochondria between WT and mutant strains **(Fig. 2A, left column)**. In contrast, the Golgi apparatus appeared more extensive and highly vesiculated in the mutants **(Fig. 2A, right column)**, consistent with previous observations in *dis* and *bas* mutants **(Godfroy et al., 2017; Godfroy et al., 2023)**. Cell wall ultrastructure was also markedly different between WT and mutant strains **(Fig. 2A-C)**: in WT, the cell wall consisted of a compact, electron-dense layer with a regular striated appearance and a thin fringe of fibrillar material **(Fig. 2B)**, whereas in all mutants, both the electron-dense striated layer and the fringe of fibrillar material were visibly thicker **(Fig. 2C)**. This difference was statistically significant, as confirmed by quantification of cell wall thickness **(Fig. 2D)**. Additionally, clustered vesicles were observed in close proximity to the cell wall of the mutants, potentially reflecting increased cargo delivery to this structure **(Fig. 2C)**.

The organisation of the microtubule array relative to the germination axis was also assessed, as it has been previously implicated in basal cell specification in both the *dis* and *bas* mutants **(Godfroy et al., 2017; Godfroy et al., 2023)**. In WT the microtubule network consisted of a small number of gently curved bundles (three to four per cell) running roughly parallel to the growth axis **(Fig. 2E)**. In contrast, in Ec772, Ec802 and Ec875 the microtubule bundles appeared more numerous than in WT, and in all four mutant strains the parallel organisation relative to the growth axis was lost in favour of a wavy, criss-crossed pattern **(Fig. 2E)**. These results are in line with previous data showing a similarly atypical microtubule bundle arrangement in *dis* and *bas* mutants, which was hypothesised to disrupt the distribution of cell fate determinants and, consequently, cell identity specification **(Godfroy et al., 2017; Godfroy et al., 2023)**.

### Developmental mutants retain asexual reproductive capacity but fail to complete the sexual life cycle

Given the predominance of upright-like cell morphologies in most mutants, we next investigated whether these cells retained the reproductive functions of WT upright tissue, which produces both unilocular and plurilocular sporangia, involved in the sexual and asexual phases of the life cycle, respectively **(Fig. 1A)**.

Sexual reproduction was severely compromised in all four mutants: unilocular sporangia were rarely observed and, when present, were incompletely filled with no detectable release of meiospores **(Fig. S3)**. Consequently, the mutants were unable to generate the gametophyte generation, preventing the completion of the sexual life cycle.

Plurilocular sporangia also exhibited morphological abnormalities, being significantly shorter and wider than those of WT **(Fig. 3A-B)**. In WT, these structures develop from a single cell through successive, spatially coordinated mitotic divisions, initially along the longitudinal axis to form a row of cells, followed by transverse divisions that generate a regular array of locules **(Charrier et al., 2008; Lofthouse and Capon, 1975)**. The altered width and length proportions of plurilocular sporangia in the four newly isolated mutants, as well as in *dis* and *bas* mutants, suggest defects in the spatial organisation of these divisions. Nevertheless, quantification of spore biomass released relative to algal biomass revealed a non-significant increase in asexual reproductive output in all four mutants, as well as in *dis* and *bas* mutants compared with WT **(Fig. 3C)**. Thus, despite abnormalities in plurilocular sporangia morphology, asexual reproductive output was maintained, whereas progression through the sexual life cycle was severely impaired.

**Figure 3.**
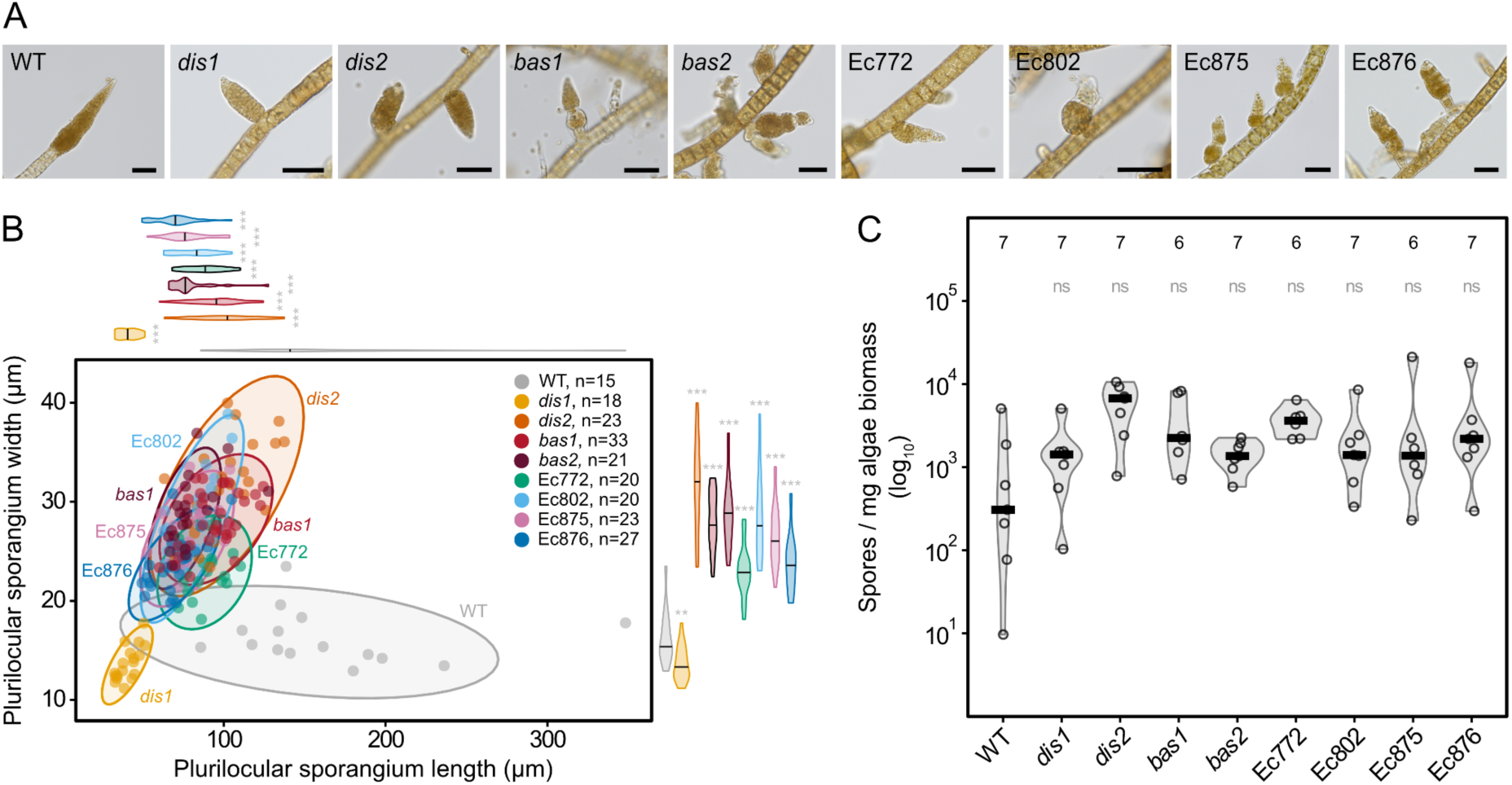
Asexual reproductive structures of mutagenized strains. **(A)** Representative brightfield images of plurilocular sporangia of WT and mutant parthenosporophytes. Scale bar = 50 μm. **(B)** Scatter plot of length and width distribution of individual plurilocular sporangia in WT and mutant strains. Summarizing boxplots for length and width are shown on top and on the right, respectively. n = number of measured plurilocular sporangia. Statistical differences between WT and mutant plurilocular sporangia were assessed using two-sided Wilcoxon rank-sum tests. Significance values are represented by the grey asterisks. P-values are detailed in **Table S11**. **(C)** Quantification of released mitospores per unit of algal biomass in WT and mutant strains. The numbers on top of the plot represent the number of independent mitospore releases performed per strain. Statistical differences between WT and mutants were assessed using two-sided Wilcoxon rank-sum tests. P-values and significance levels are indicated in grey.

### Transcriptomic profiling uncovers divergent gene expression signatures across mutants

To investigate the molecular bases of these phenotypes, we performed RNA-seq on all mutant strains at the 2- to 5-cell stage, the window in which cell identity is established following germination. Principal component analysis (PCA) of all samples **(Fig. 4A)** revealed that PC2 (20.9% of variance) separates WT from all mutant strains, while PC1 (40.6% of variance) primarily separates *bas2* from the remaining strains, with WT, *bas1*, and Ec875 occupying intermediate positions. PC3 further distinguishes *dis1* and *dis2* from the remaining strains. Overall, these findings reveal that convergent mutant phenotypes are associated with distinct gene expression profiles. Remarkably, Ec876, which shows the most pronounced morphological deviations **(Fig. 1I)**, does not occupy an outlier position in the PCA, suggesting a decoupling between the specific morphological identity of Ec876 and its transcriptional signature.

**Figure 4.**
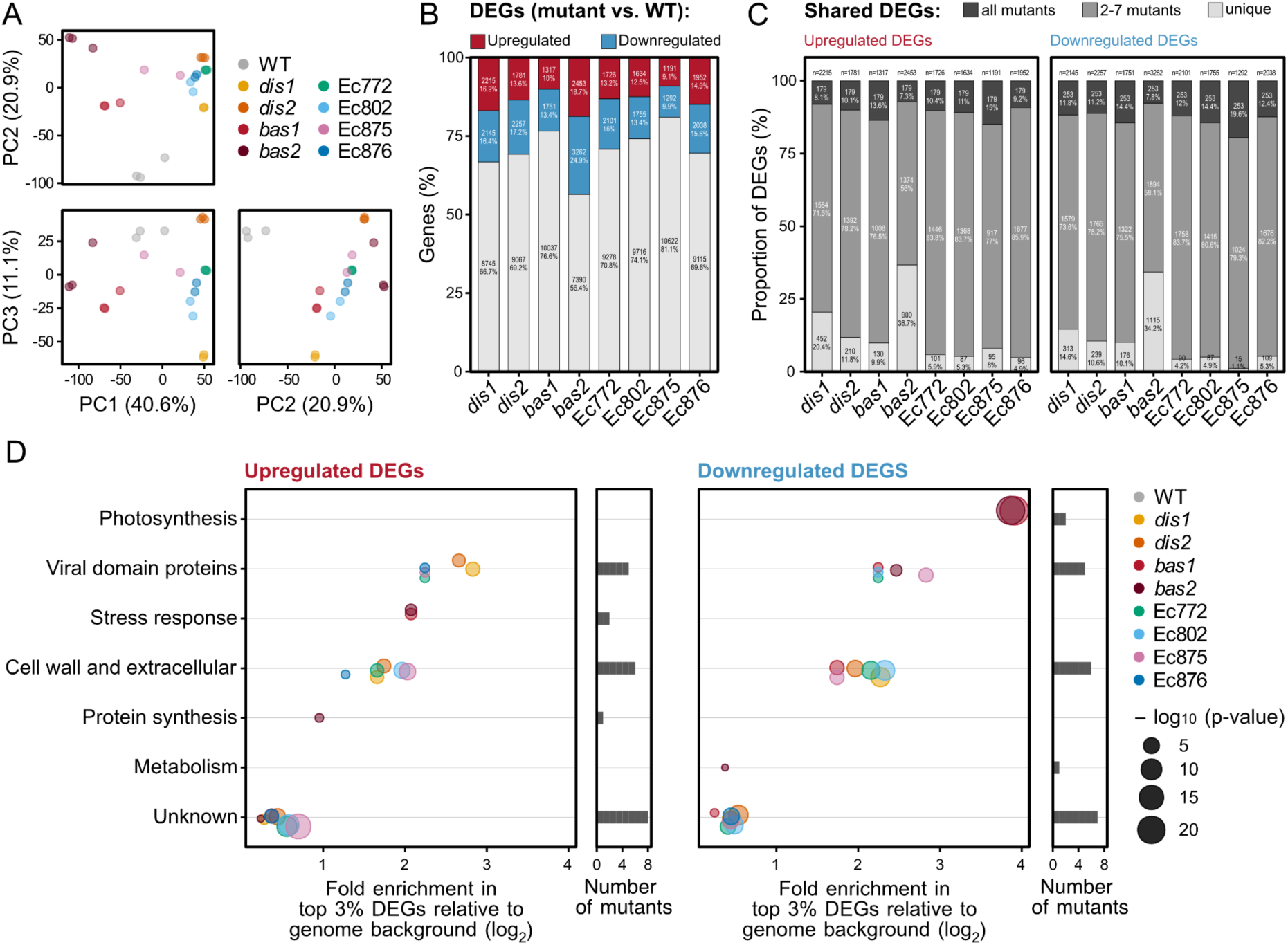
Transcriptional profiling of mutagenized strains. **(A)** Principal component analysis (PCA) of RNA-seq samples from WT and mutant strains. **(B)** Proportion of differentially expressed genes (DEGs) up- and downregulated in each mutant strain relative to WT. Numbers inside bars indicate gene counts and percentages for each category. **(C)** Proportion of upregulated (left) and downregulated (right) DEGs shared across all mutants, a subset of 2-7 mutants, or unique to a single mutant. Numbers inside bars indicate gene counts and percentages for each category; n indicates the total number of DEGs for each mutant. **(D)** Significant fold enrichment of manually curated functional annotations among the top 3% DEGs (relative to the genome background) for upregulated (top) and downregulated (bottom) genes. Statistical significance for fold enrichment was calculated using a Fisher’s exact test. Dot size indicates the significance value.

Using these data, we performed a gene expression analysis to identify differentially expressed genes (DEGs) in each strain **(Table S15)**. A substantial fraction of the transcriptome was altered in all mutants, with 18.2% to 43.6% of genes being up- or downregulated across strains when compared to the WT **(Fig. 4B)**. While the majority of DEGs were shared between at least two strains, only a small fraction was commonly deregulated across all strains (7.3% to 19.6% of DEGs, **Fig. 4C**). GO term enrichment analysis revealed that processes related to translation, ribosome biogenesis, and rRNA processing were commonly enriched across several strains, as well as within the shared DEG set **(Fig. S4, Table S16–S17)**. However, GO enrichment analysis failed to yield significant terms for downregulated genes in some mutants or within the shared DEG set. This lack of enrichment could be due to the limited GO annotation for brown algae, which stems from the high proportion of novel, lineage-specific genes in this group **(Denoeud et al., 2024)**, as well as the fact that a large fraction of the transcriptome is differentially expressed. This global deregulation likely reflects a pleiotropic effect of the mutations on cell physiology, which simultaneously limits the statistical power to detect specific enrichment. To circumvent these limitations, we examined manually curated annotations of the top 3% of DEGs in each mutant **(see Methods, Table S15)**, which revealed an enrichment in broad functional categories such as photosynthesis, protein synthesis, and metabolism, among others **(Fig. 4D**). Consistent with the ultrastructural phenotypes described above, cell wall-associated processes were also enriched among both up- and downregulated genes in multiple mutant strains.

Among the enriched functional categories were genes containing virus-derived domains. These domains are hypothesised to originate from large DNA Phaeoviruses that reside in the genome as endogenous viral elements (EVEs), and the expansion of genes carrying these domains correlates with the increase in complexity and diversity within brown algae **(Denoeud et al., 2024)**. Interestingly, the only functionally characterised gene carrying this virus-derived domain is *IMM* (*IMMEDIATE UPRIGHT*), which is essential for establishing the basal system in sporophytes by ensuring the first cell division specifies two basal daughter cells rather than a gametophyte-like rhizoid and an upright cell **(Macaisne et al., 2017; Peters et al., 2008)**.

Together, these results indicate that the mutants show some transcriptional convergence, most notably in cell wall-associated processes, consistent with the phenotypes described above. Nevertheless, the fact that a substantial fraction of DEGs and functional categories are not common suggests that the shared morphological phenotype does not arise from a single convergent molecular program, but may instead be reached through distinct transcriptional trajectories.

### Co-expression network analysis reveals a restricted set of shared molecular processes

To determine whether the transcriptional changes observed across mutants involve common sets of co-regulated genes, we performed weighted gene co-expression network analysis (WGCNA) (Langfelder and Horvath, 2008), which groups genes into modules according to their expression patterns across samples, independently of differential expression analysis. Correlation of module eigengenes with mutant strain identity revealed a substantial heterogeneity in module-strain associations **(Fig. 5A)**. Several modules (magenta, lightyellow, grey60 and green) were significantly positively correlated with WT and showed negative or non-significant correlations with most mutants **(Fig. 5A, Fig. S5)**. However, no single module was significantly associated with all eight mutant strains, and several modules (e.g. blue, midnightblue, cyan, lightcyan and lightgreen) displayed correlations of opposite signs across mutants, in some cases even between the two *dis* or *bas* alleles. These results suggest that the transcriptional changes associated with the mutant phenotypes are not concentrated within specific modules, but are instead distributed across the co-expression network.

**Figure 5.**
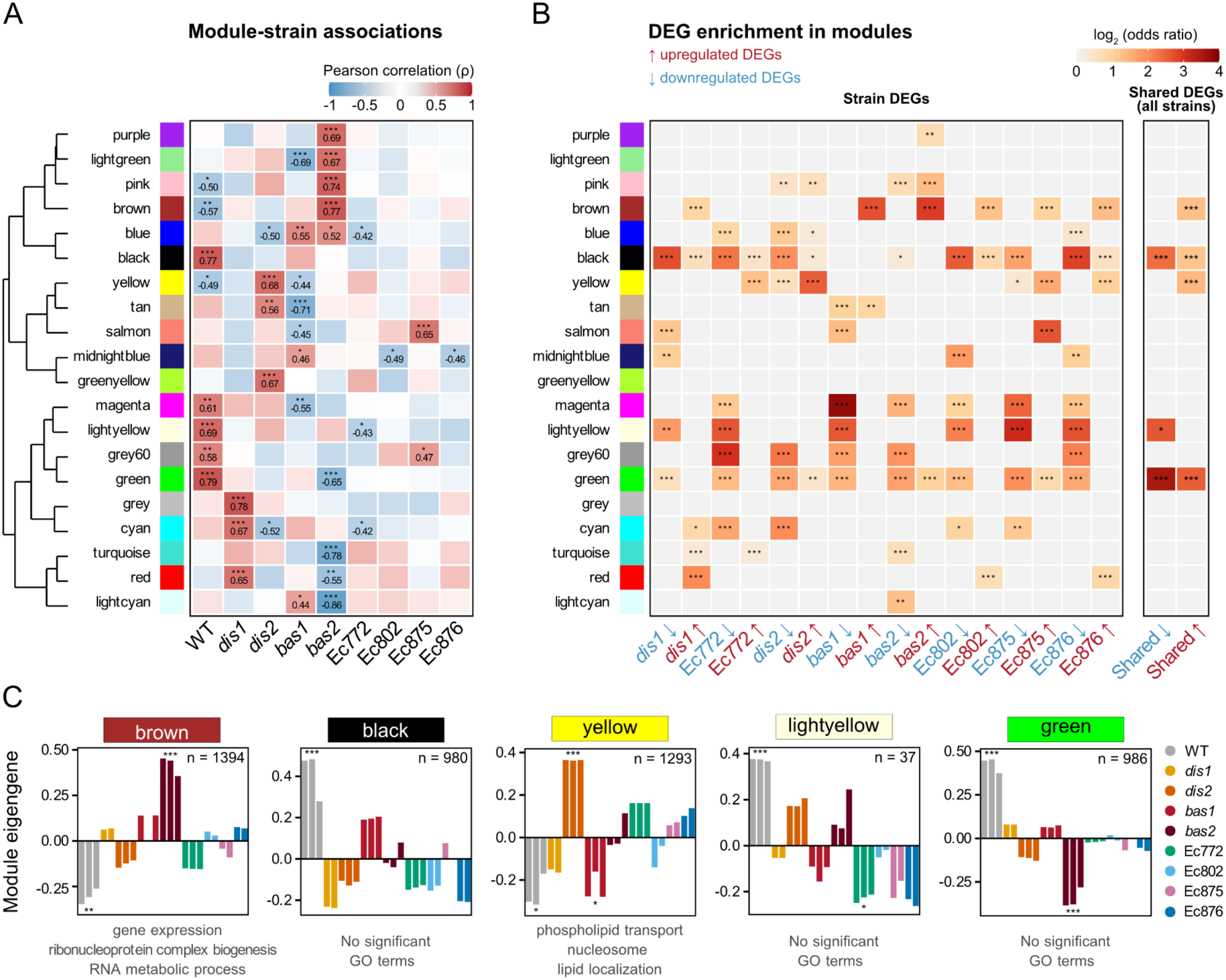
Weighted gene co-expression network analysis (WGCNA) of mutant strains. **(A)** Pearson correlation between co-expression module eigengenes and each genotype (WT and mutant strains). Modules are hierarchically clustered by eigengene similarity (left dendrogram) and color-coded. Cells containing values represent the correlation coefficient for significant modules. **(B)** Enrichment of strain-specific up- and downregulated DEGs (left) and shared DEGs (right) within each co-expression module. The color scale indicates the log2(odds ratio). Only significant enrichments are shown. Significance was determined using a Fisher’s exact test. **(C)** Module eigengene values across individual samples for the five modules enriched for shared DEGs in (B). n indicates the number of genes in each module. Significantly associated strains are indicated by the stars. Significantly enriched GO terms, where present, are indicated below each plot.

Nevertheless, we sought to determine whether specific modules were preferentially associated with the transcriptional changes observed in our DEG analysis. We therefore examined whether the DEGs identified in each mutant **(Fig. 4B)**, as well as those shared across all mutants, were overrepresented within specific co-expression modules **(Fig. 5B)**. Five modules (black, green, and to a lesser extent brown, yellow and lightyellow) were consistently enriched for DEGs across multiple mutants and were also the only modules significantly enriched for the shared DEG set. In contrast, DEG enrichment in the remaining modules was largely restricted to individual mutants or to a small subset of mutants. We next examined the functional composition of these five modules; however, only brown and yellow showed significant GO enrichment **(Fig. 5C)**: the yellow module was annotated for phospholipid transport, nucleosome and lipid transport, whereas the brown module was annotated for gene expression, ribonucleoprotein complex biogenesis, and RNA metabolic process. The black, green and lightyellow modules showed no significant functional enrichment, leaving their biological roles unresolved.

Together, these results show that the convergent developmental defects of the mutants are associated with only a partially shared transcriptional response, limited to a small number of co-expression modules. Although several of these modules lack a clear functional signature, the identification of RNA metabolic processes, gene expression, phospholipid transport and nucleosome functions points to common molecular processes that may accompany the loss of normal cell-type differentiation.

## Discussion

### Decoupling of cell morphology and identity

Forward genetic screens have been instrumental in identifying developmental pathways controlling the establishment of multicellular body plans **(Mayer et al., 1991; Nüsslein-Volhard and Wieschaus, 1980)**. Here, we isolated four *Ectocarpus* mutants with simplified body plans, using loss of substrate attachment as a proxy for defective basal system development. Although the causal mutations in these strains have yet to be identified, mutations at the *BAS*, *DIS* and *IMM* coding regions have been ruled out **(Fig. S1)**. Nevertheless, their phenotypic and subcellular characteristics, particularly the defects in Golgi morphology and cytoskeletal organisation, closely resemble those of *dis* and *bas* mutants **(Godfroy et al., 2017; Godfroy et al., 2023)**. In all the mutants identified here, as well as in *dis* and *bas*, the first division produces daughter cells with distinct developmental behaviours: one gives rise to a proliferating, upright-like filament, whereas the other forms a non-proliferative terminal cell **(Fig. 1B)**. Although the identity of this terminal cell remains unclear, this phenotype is consistent with the model of separate apical and basal identity determinants previously proposed for *Ectocarpus* **(Godfroy et al., 2017)**. In this model, failure to produce, distribute or respond to the basal determinant would prevent basal identity specification, leaving one daughter cell without either determinant, while the other would retain the apical determinant and develop into an upright-like filament. By identifying additional mutants with similar subcellular defects and a failure in basal system specification, our study reinforces the conclusion that the precise spatial organisation of the cell during germination and the first division is a fundamental requirement for the establishment of cell identity and the overall body plan in *Ectocarpus*.

Among the mutants identified in this study, Ec876 provides a particularly striking example of the uncoupling of cell morphology from developmental identity. The thalli of this mutant comprise a mixture of square, elongated and round cells, with the latter, normally characteristic of the basal system, predominating in this mutant **(Fig. 1I)**. Despite their basal-like morphology, these cells fail to establish a functional attachment system, and reproductive structures differentiate directly from the morphologically heterogeneous thallus. Two developmental scenarios could account for this phenotype: Ec876 may be defective in the specification of basal and upright cell identities, resulting in a spatially disorganised mixture of cell types; alternatively, all cells may retain an upright identity but fail to execute the associated cell shape programme. The latter interpretation is more consistent with the transcriptional profile of Ec876, which does not differ markedly from the transcriptional profiles of the other mutants, despite its distinctive morphology **(Fig. 4A)**. These observations suggest that the developmental programmes governing cell identity and cell shape are at least partially separable in *Ectocarpus*, and that the acquisition of the morphological characteristics of a given cell type is not necessarily accompanied by the acquisition of its functional identity. However, as bulk RNA-seq cannot resolve the molecular identities of individual cells, distinguishing between these possibilities will require cell-type-specific markers or single-cell RNA-seq, neither of which is currently available for brown algae.

The decoupling between cell morphology and developmental identity is also observed in other complex multicellular eukaryotes. In land plants, for example, callus formation was traditionally considered a process of dedifferentiation, but studies in *Arabidopsis* have shown that callus induction often involves activation of a root developmental program, even when the tissue originates from aerial organs **(Sugimoto et al., 2010)**. Similarly, during salamander limb regeneration, cells contribute to a morphologically relatively homogeneous blastema while retaining aspects of their original lineage identity **(Tanaka and Reddien, 2011)**. These examples illustrate that morphological similarity does not necessarily imply equivalent molecular identity or developmental potential. Our findings suggest that a similar distinction between morphology and cell identity may exist in brown algae, highlighting a shared feature of developmental organisation across independently evolved complex multicellular lineages.

### Defects in basal system development are associated with impaired sexual reproduction

Despite retaining the capacity to produce plurilocular sporangia and release asexual spores, all four newly isolated mutants exhibit severe defects in sexual reproduction: unilocular sporangia are rarely formed and when present, are abnormal and fail to release meiospores. The retention of asexual reproductive capacity indicates that the mutations do not compromise reproductive development indiscriminately, but preferentially affect the sexual pathway.

A similar phenotype has been described in *bas* mutants **(Godfroy et al., 2023)**, pointing to a possible link between basal system development and sexual reproduction. This connection is particularly intriguing given that unilocular sporangia develop on upright filaments rather than within the basal system. One possibility is that basal cell identity specification and sexual reproductive development share common regulatory components or cellular requirements, potentially involving the cytoskeletal, cell wall and secretory machineries disrupted in these mutants. The recurrence of this phenotype across all mutant strains points to a common developmental constraint rather than a gene-specific effect. Alternatively, the reproductive defects may reflect broader pleiotropic consequences of perturbing early development.

In land plants, mutations affecting early patterning and meristem organisation can also have profound consequences for reproductive development (Laux et al., 1996), illustrating how perturbations of vegetative development can affect subsequent reproductive competence. In this context, the remarkable reproductive plasticity of brown algae is particularly relevant: in *Ectocarpus* and in the kelp *Laminaria pallida*, sexual and asexual reproduction occur in natural populations, and the deployment of each mode is flexible **(Couceiro et al., 2015; Liesner et al., 2026)**. It is therefore conceivable that perturbations of vegetative development favour the deployment of the asexual reproductive programme, allowing propagation despite defects in thallus organisation. Alternatively, the development of asexual reproductive structures may simply be more resilient to developmental perturbations than that of sexual reproductive structures. Regardless of the underlying mechanism, the consistent association between defective basal system development and impaired sexual reproduction suggests that the completion of the sexual life cycle is subject to more stringent developmental constraints than asexual propagation in *Ectocarpus*.

### Convergent developmental defects arise from divergent transcriptional programs

A key finding of this study is that mutants with convergent developmental phenotypes show substantially different transcriptional profiles. Although all strains are defective in basal system development, only a restricted subset of DEGs is shared across mutants **(Fig. 4C)**, and transcriptional convergence at the co-expression level is low and restricted to a few specific modules **(Fig. 5)**. This shows that similar developmental outcomes are not necessarily driven by a single unified transcriptional program. This pattern echoes concepts widely discussed in evo-devo and systems biology, such as network redundancy and distributed regulatory control. In particular, our results illustrate a ‘many-to-one’ mapping between genotype and phenotype, where convergent morphological outcomes are achieved through diverse and non-identical molecular trajectories **(Ahnert, 2017; Edelman and Gally, 2001; Mason et al., 2015)**.

Despite the overall transcriptional divergence, the identification of a limited set of co-expression modules consistently enriched for DEGs across mutants provides a window into the processes underlying their shared developmental defects. These modules were enriched for RNA metabolic processes, gene expression, lipid transport and localisation, and nucleosome functions **(Fig. 5C)**. These findings, complemented by the enrichment of translation and ribosome biogenesis GO terms among shared DEGs **(Fig. S4)**, suggest that a fundamental reorganisation of the protein synthesis, gene expression, and lipid transport machineries accompanies the loss of basal identity. Furthermore, manual annotation of the most strongly deregulated genes highlighted cell wall-associated processes as a recurring category across strains **(Fig. 4D)**. These molecular signatures are consistent with the ultrastructural abnormalities observed in our mutants, particularly the altered Golgi morphology and thickened cell walls, suggesting that the failure to specify cell identity is intrinsically linked to a broader disruption of cellular organisation and secretory pathways.

Among the genes commonly deregulated across mutants, those containing virus-derived domains are of particular interest. This gene family is largely restricted to brown algae, and its expansion is associated with the evolutionary diversification of this lineage **(Denoeud et al., 2024; Lotharukpong et al., 2026)**. These genes are hypothesised to have originated via horizontal gene transfer from giant Phaeoviruses capable of integrating into brown algal genomes **(Denoeud et al., 2024; Duchêne et al., 2026)**. One such gene, *IMMEDIATE UPRIGHT* (*IMM*), is the only functionally characterised member of this family in brown algae and is known to regulate cell identity specification in *Ectocarpus* (**Macaisne et al., 2017; Peters et al., 2008)**. In *imm* mutants, the normal sporophytic basal developmental program is replaced by a gametophyte-like rhizoid, indicating that basal identity is established but incorrectly specified relative to the life-cycle generation. In contrast, the phenotypes of *dis*, *bas*, and the newly isolated mutants are consistent with a complete failure to establish basal identity.

The recurrent differential expression of genes containing virus-derived domains in mutants defective in basal development, coupled with the established role of *IMM*, suggests that this gene class may contribute more broadly to cell identity specification in brown algae. Given their lineage-specific nature, further functional studies will be essential to determine whether these genes constitute developmental regulators that evolved specifically within the brown algal lineage.

### What constrains the simplification of a complex multicellular body plan?

An intriguing observation from our screen is that, despite isolating mutants with severely simplified body plans, none reverted to a unicellular state or produced a thallus composed exclusively of morphologically identical cells. Although our screening strategy primarily targeted defects in substrate attachment, a loss of multicellularity would have represented a conspicuous phenotype. The absence of such mutants raises the possibility that the simplification of an established multicellular body plan is subject to developmental constraints, and that the mechanisms underlying multicellularity and cell differentiation may be more deeply entrenched than those governing higher-order body plan organisation.

Importantly, loss of normal basal system development does not eliminate cellular differentiation. Even in mutants with severely reduced basal systems, the resulting algae retain different morphological cell types, with a defined growth axis. This suggests that disrupting one aspect of cell identity specification is insufficient to eliminate the broader developmental organisation of the thallus. In other words, the mechanisms controlling individual cell identities may be at least partly separable from those required to maintain multicellularity.

This observation raises questions about the evolutionary reversibility of complex multicellularity. The emergence of complex multicellular organisms required the evolution and integration of mechanisms controlling cell differentiation, proliferation, spatial organisation and reproductive development. Once these processes become interconnected, the loss of individual developmental functions may not be sufficient to restore a simpler ancestral state. Instead, dependencies between developmental processes may constrain the extent to which a multicellular body plan can be simplified without compromising viability **(Grosberg and Strathmann, 2007; Libby and Ratcliff, 2014; Muñoz-Gómez et al., 2021)**. Future screens specifically targeting the loss of cellular differentiation, combined with identification of causal mutations and combinatorial genetic perturbations, could test whether multicellular organisation can be progressively dismantled or whether particular developmental dependencies prevent further simplification.

Brown algae provide an interesting system in which to investigate these questions because they independently evolved complex multicellularity, and exhibit considerable reproductive and developmental plasticity, including regenerative ability and changes in developmental fate **(Charrier et al., 2012; Liesner et al., 2026)**. Callus-like growth has also been experimentally induced in the brown alga *Fucus vesiculosus* **(Zayed et al., 2019)**, although whether these tissues represent undifferentiated cellular states remains unclear. The relationship between developmental reprogramming and the genetic loss of cell identity therefore deserves further investigation.

Overall, our findings reinforce the value of forward genetic screens for uncovering the developmental logic of non-model multicellular lineages. By isolating mutants with simplified body plans, we have validated that the first cell division, and the associated reorganisation of the cytoskeleton, Golgi apparatus, and cell wall, are central events in the establishment of cell identity in *Ectocarpus*. Our results demonstrate that cell morphology is not always a reliable proxy for cell identity, a distinction that may be particularly relevant in organisms with high developmental plasticity and capacity for regeneration, such as brown algae. This decoupling suggests that similar developmental outcomes can be reached through diverse molecular trajectories, highlighting a ‘many-to-one’ mapping between genotype and phenotype. Furthermore, the identification of virus-derived domain proteins as candidate regulators suggests that brown algae may rely on a distinct set of molecular players to control key developmental pathways. More broadly, by revealing which aspects of multicellular organisation persist when specific developmental processes are disrupted, this work provides new insights into the dependencies that maintain complex multicellularity and the evolutionary mechanisms that govern cell identity in an independently evolved eukaryotic lineage.

## Materials and Methods

### Algae strains and phenotypic screen

Mutant strains were generated by UV- or EMS-treatment of *Ectocarpus sp. 7* Ec32 gametes, as previously described **(Coelho et al., 2011; Godfroy et al., 2015)** and summarised in **Fig. 1A**. Unfertilised gametes develop parthenogenetically into haploid parthenosporophytes, which attach to the substrate via their basal cell system. The phenotypic screen conducted here consisted of selecting parthenosporophytes with reduced ability to attach to the substrate, as a proxy for loss of basal system function. All strains used, and their respective mutagenesis conditions, are detailed in **Table S1**. Ectocarpus sp. 7 Ec32 was used as the wild-type (WT) control, and the previously published mutant alleles of *DISTAG* (*dis1* and *dis2*) **(Godfroy et al., 2017)**, and *BASELESS* (*bas1* and *bas2*) **(Godfroy et al., 2023)** were also used as control strains for comparative purposes. All strains were cultured under standard growth conditions for *Ectocarpus*, as described previously **(Coelho et al., 2012b)**.

### Phenotypic follow-up

Detailed phenotypic characterisation of growth and development was achieved through periodic follow-up imaging: freshly released mitospores from Ec32, mutant strains, and control strains were cultured in 35-mm gridded plates (μ-Dish 35 mm Grid-500; ibidi) and imaged at 0, 11, 18, 24, and 40 days after release (DAR) on an inverted microscope (Axio Observer Z1/7; Zeiss), using tile-scan acquisition to generate stitched, full-plate mosaics and thereby capture multiple individuals per plate at each time point. Three biological replicates, each originating from an independent mitospore release, were analysed. For each strain, spore germination **(Table S2)**, cell dimensions and shape **(Tables S3-S4)**, and growth patterns **(Tables S5-S7)** were measured as described below.

### Mitospore germination

To assess the growth polarity following the first cell division we followed the germination of Ec32 and mutant individuals **(Fig. 1C-E)**. An individual was classified as exhibiting bipolar germination if it displayed two opposite active growth tips (elongated, wavy, and less pigmented cells). If it presented only one active growth tip, it was considered to exhibit unipolar germination. Statistical differences in bipolar/unipolar germination ratios between mutants and WT were assessed using a Fisher’s exact test. Raw data and the results of the statistical tests are available in **Table S2**.

### Cell shape

The length and width of all cells were measured in 5 parthenosporophytes per strain **(Fig. 1I)**, 24 DAR. In the control strain Ec32, cells of the basal and upright systems were measured separately. Cell shape categories (round, elongated and square) were defined using a previously published formula **(Le Bail et al., 2008)**: Ratio = Cell Length / Cell Width. If Ratio > 1.5, the cell was classified as elongated (E). If Ratio ≤ 1.5, cell shape was further determined by visual inspection, since both round and square cells fall within this range, yielding a final classification of round (R) or square (S) cells. Statistical differences between mutants and WT basal or WT upright tissue were assessed using a Fisher’s exact test. Raw data and the results of the statistical tests are available in **Tables S3-S4**.

### Growth measurements

Spore area of Ec32, mutant strains, and control strains was measured immediately after spore release (0 DAR), by using ImageJ to measure the area of 10 randomly selected spores per genotype, across three biological replicates **(Fig. S2A)**. Total area and cell number of individual algal thalli in Ec32, mutant strains, and control strains were measured at 18 DAR using ImageJ, across three biological replicates **(Fig. S2B-C)**. Statistical comparisons were performed between each mutant strain and the WT using two-sided Wilcoxon rank-sum tests. Raw data and the results of the statistical tests are available in **Tables S5-S7**.

### Plurilocular sporangia morphology and mitospore release

To characterise the reproductive structures of mutant strains, a minimum of 15 mature plurilocular sporangia were selected per strain at 40 DAR, and their length and width were measured using ImageJ **(Fig. 3B)**. Statistical comparisons were performed between each mutant strain and the WT using two-sided Wilcoxon rank-sum tests. Raw data and the results of the statistical tests are available in **Tables S10-S11**.

Mitospore release was also measured in all strains by inducing release with ice-cold water and a light stimulus for 30 minutes **(Fig. 3C)**. After this period, all the water was collected, and spore concentration was measured using the Invitrogen Countess 3 FL Automated Cell Counter (Invitrogen). Mitospore counts were normalised to the fresh weight of algal biomass. Six to seven independent mitospore releases were performed on each strain. Statistical comparisons were performed between each mutant strain and the WT using two-sided Wilcoxon rank-sum tests. Raw data and the results of the statistical tests are available in **Tables S12-S13**.

### Transmission electron microscopy

For transmission electron microscopy (TEM), mitospores of Ec32 and mutant strains were collected immediately after release using cellulose capillaries. The capillaries were then cultured at 14 °C under a 12:12 h light/dark photoperiod at low light intensity (∼5 µE m⁻² s⁻¹). Samples were high-pressure frozen at 8 DAR, at the 2- to 5-cell stage (HPF Compact 03; Engineering Office M. Wohlwend GmbH), and subjected to freeze substitution (AFS2; Leica Microsystems) in 0.2% osmium tetroxide (OsO₄) and 0.1% uranyl acetate in acetone with 1.5% H₂O. Samples were embedded in Epon resin, and ultrathin sections were stained with uranyl acetate and lead citrate. Imaging was carried out on a JEM-2100Plus (Jeol) operated at 200 kV.

Cell wall thickness was quantified from TEM micrographs in ImageJ. For each cell, 10 perpendicular measurements were taken at evenly spaced positions along well-preserved wall regions. At least 5 cells were analysed per genotype. Statistical comparisons were performed between WT and each mutant strain using two-sided Wilcoxon rank-sum tests. Raw data and the results of the statistical tests are available in **Tables S8-S9**.

### Immunofluorescence

Ec32 and mutant parthenosporophytes were collected at 8 DAR, at which point cultures included cells at various developmental stages, ranging from 1-cell (already growing, with the typical pear-shaped growing tip) to 2- to 5-cell filaments. Sample preparation was adapted from **(Coelho et al., 2012c)**. Briefly, Ectocarpus mitospores were settled onto coverslips and fixed at 8 DAR in natural seawater (NSW) containing 3% (w/v) paraformaldehyde, 0.5% (w/v) glutaraldehyde, and 1x PHEM buffer (60 mM PIPES, 25 mM HEPES, 10 mM EGTA, 2 mM MgCl₂, pH 7.4) for 30 minutes at room temperature. Samples were then washed in PBS and permeabilised with 5% (v/v) Triton X-100 in PBS (PBST) for 30 minutes at room temperature, followed by rinsing in PBS. To reduce autofluorescence, samples were treated with 0.1% (w/v) sodium borohydride in PBS for 20 minutes at room temperature and washed again in PBS. Blocking was performed using a solution of 2.5% (w/v) non-fat dry milk, 5% (v/v) normal goat serum, and 0.1% (w/v) sodium azide (NaN₃) in PBS for 60 minutes at 37 °C. Primary antibody incubation was then carried out for 60 minutes at 37 °C using mouse anti-α-tubulin (1:500; DM1A, Sigma-Aldrich) diluted in PBS. After rinsing with PBS, samples were incubated for 60 minutes at 37 °C with the secondary antibody Alexa Fluor 488-conjugated goat anti-mouse IgG (1:1000, Sigma-Aldrich), also diluted in PBS. Following the final PBS washes, coverslips were mounted using Vectashield Antifade Mounting Medium with DAPI (Vector Laboratories) and sealed with ProLong Coverslip Sealant (Invitrogen). Imaging was performed on a Zeiss LSM 780 NLO laser scanning confocal microscope equipped with an Airyscan detection module, and focused on 1-celled individuals with a growing tip, in order to better understand microtubule distribution immediately prior to cell division.

### RNA extraction, RNA-seq library preparation and sequencing

RNA of 2- to 5-cell stage WT (Ec32) and mutant (*dis1, dis2, bas1, bas2*, Ec772, Ec802, Ec875 and Ec876) parthenosporophytes was extracted as described previously **(Lotharukpong et al., 2024)** for 2-3 biological replicates per genotype **(Table S14)**. Library preparation was performed using the NEBNext Ultra II Directional RNA Library Prep Kit for Illumina (NEB), and sequenced in a NextSeq 2000 (Illumina).

### Differential gene expression, GO enrichment and WGCNA analyses

Illumina RNA-seq read data were cleaned using trimmomatic (v.0.39) **(Bolger et al., 2014)** prior to pseudo-mapping onto the *Ectocarpus sp. 7* reference transcriptome (mRNA from genome v5) **(Liu et al., 2024)** using kallisto (v.0.46.2) (**Bray et al., 2016)**. Gene expression quantification was then analysed on R (v.4.6.2) **(R Core Team, 2017)**. Raw data were first loaded and merged using tximport (v1.40) **(Soneson et al., 2016)** and then normalised using the DESeq2 (v.1.32.0) **(Love et al., 2014)** and the vsn (v.3.80) **(Huber et al., 2002)** packages. Genes with mean expression over all samples below 1 TPM were filtered out, leaving 13105 analysable genes. Based on their inconsistent positioning in an initial analysis of Euclidean and Spearman rank distances and PCA, three replicates (*dis1* replicate 3, Ec876 replicate 2 and Ec802 replicate 3) were excluded from further analysis.

Differentially expressed genes were identified using DESeq2 using thresholds of adjusted p-value equal or below 0.01 and an absolute value of log2 fold change above or equal to 1 **(Table S15)**. GO term enrichment was estimated through over representation analysis using the clusterProfiler R package (v.4.21.0) **(Xu et al., 2024)**, considering an adjusted p-value equal or below 0.05. GO-term complexity was reduced using the GO slim plant subset using the GO.db **(Carlson, 2017)** and the GSEAbase **(Martin Morgan, 2017)** packages (v.3.23.1 and 1.74.0 respectively) **(Tables S16-S18)**.

Co-expressed gene clusters were generated using the WGCNA package (v.1.74) **(Langfelder and Horvath, 2008)** from DESeq2 normalised gene expression **(Table S15 and S18)**.

### Manually curated gene function annotations

Manual curation of gene function annotations for the *Ectocarpus* sp. 7 genome was performed by integrating two primary sources: 1) automated annotations generated using eggNOG-mapper (v.2.1.13, eggNOG DB v.5.0.2) **(Cantalapiedra et al., 2021)** and InterProScan (v.5.59-91.0), which were used to retrieve associated Gene Ontology (GO) terms; and 2) expert-curated functional annotations retrieved from the PhaeoExplorer database **(Denoeud et al., 2024)** (https://phaeoexplorer.sb-roscoff.fr/home/). These sources were combined to establish a manual annotation framework consisting of 24 distinct functional subcategories, with each gene assigned to a single category **(Table S15)**. To identify enriched processes, the fold enrichment of these manually curated categories was calculated among the top 3% DEGs relative to the genomic background. Statistical significance for the fold enrichment was determined using Fisher’s exact test.

## Data Availability

RNA-seq data for Ec32 and *bas* mutants is deposited in the European Nucleotide Archive under the project number PRJEB55848. RNA-seq data for the remaining mutants is deposited in the Short Read Archive (NCBI) with the BioProject number PRJNA1568641.

## Acknowledgements

This research was funded by a grant from the Betty and Gordon Moore foundation to SMC.

## Author Contributions

Conceptualization: RAB, SMC; Data Curation: RA, OG, RAB; Formal Analysis: RA, OG, RAB; Funding Acquisition: SMC Investigation: RA, OG, SC, KH, AH, MZ, RAB; Methodology: RA, OG, SC, KH, AH, MZ, RAB, SMC; Project Administration: RAB, SMC; Resources: SMC; Software: OG, RAB; Supervision: RAB, SMC; Validation: RA, OG, RAB; Visualization: RA, OG, RAB; Writing – Original Draft: RAB; Writing – Review & Editing: RAB, SMC. All authors read and approved the manuscript.

## Supplementary Figures

**Figure S1.**
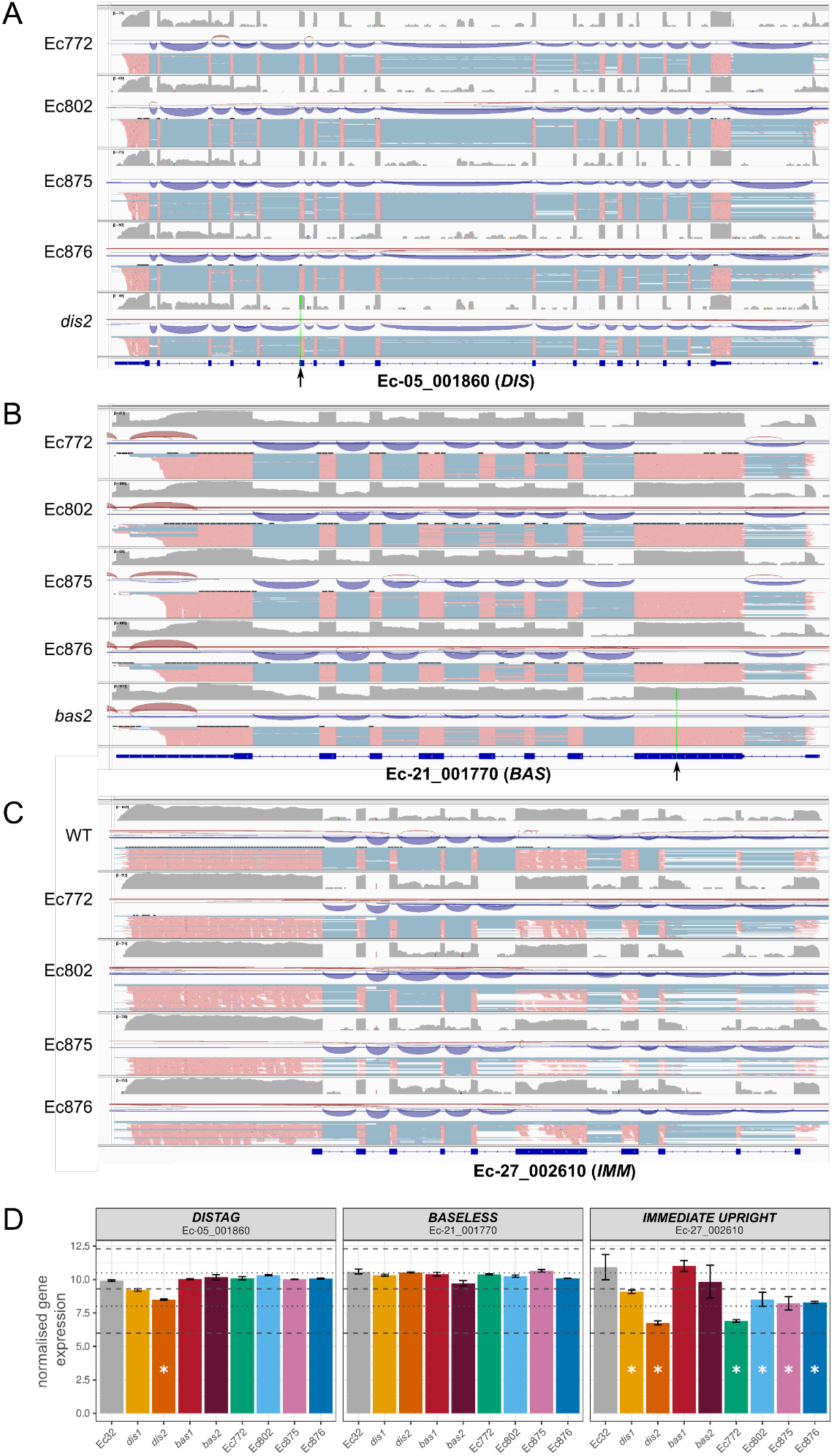
Genotyping at the *BAS*, *DIS* and *IMM* locus for all strains and expression of these genes in all strains. Screen shot of the IGV genome viewer showing for each *DISTAG (DIS)* **(A)**, *BASELESS (BAS)* **(B)** and *IMMEDIATE UPRIGHT (IMM)* **(C)** the coverage depth (upper panel) and the read mapping (lower panel) in Ec772, Ec802, Ec875 and Ec876 strains. Previously identified causal mutations in *dis2* and *bas2* strains are indicated with the black arrows and green lines. **(D)** Barplot showing normalised gene expression level per strain. Asterisks (*) indicate differential expression against Ec32 WT as determined by DESeq2 analysis. Horizontal lines indicate the percentile of all gene expression level distribution, dashed lines highlight the 5th, 50th and 90th percentiles, respectively, while dotted lines represent the 25th and 75th percentiles.

**Figure S2.**
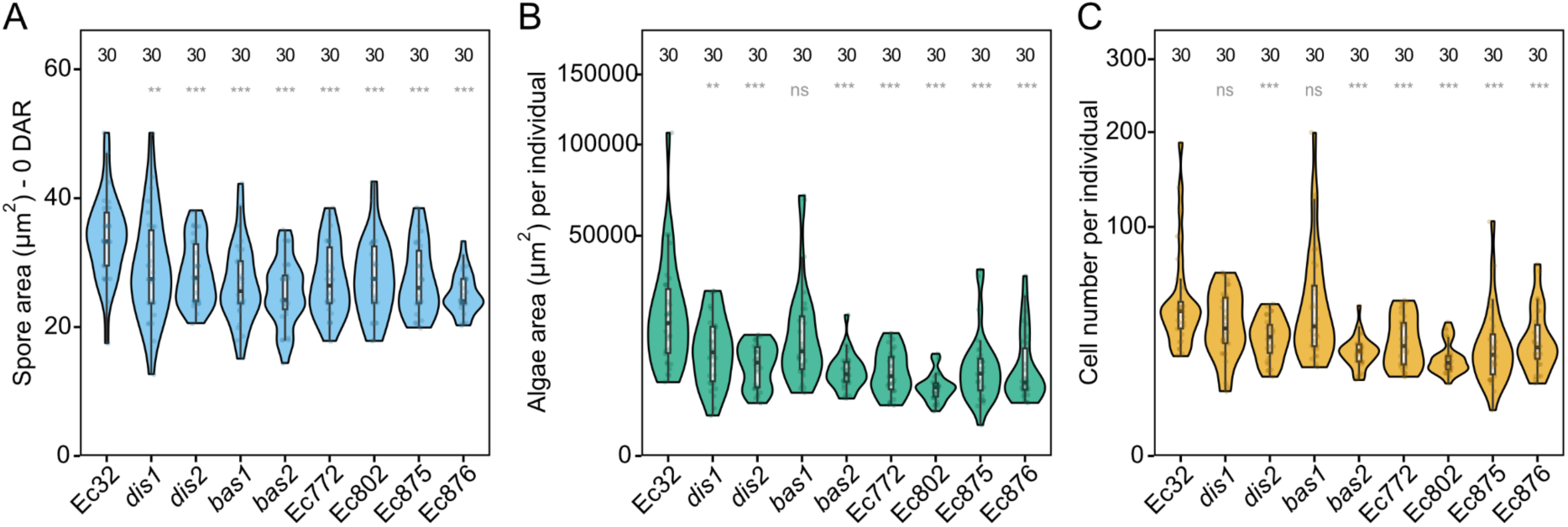
Mitospore area, algae thalli area and cell number per individual across *Ectocarpus* mutant alleles. Violin plots show the distribution of **(A)** mitospore area at day 0 after spore release (DAR), **(B)** area of individual algae thalli at 18 DAR, and **(C)** cell number of each individual at 18 DAR, across wild-type (Ec32) and mutant strains. White boxplots within each violin plot indicate the median and interquartile range. Numbers above each violin indicate the total number of spores/thalli/cells measured, pooled across all three biological replicates for each strain. Statistical comparisons were performed between each mutant strain and the WT using two-sided Wilcoxon rank-sum tests. P-values and significance levels are indicated in grey and detailed in **Table S7**.

**Figure S3.**
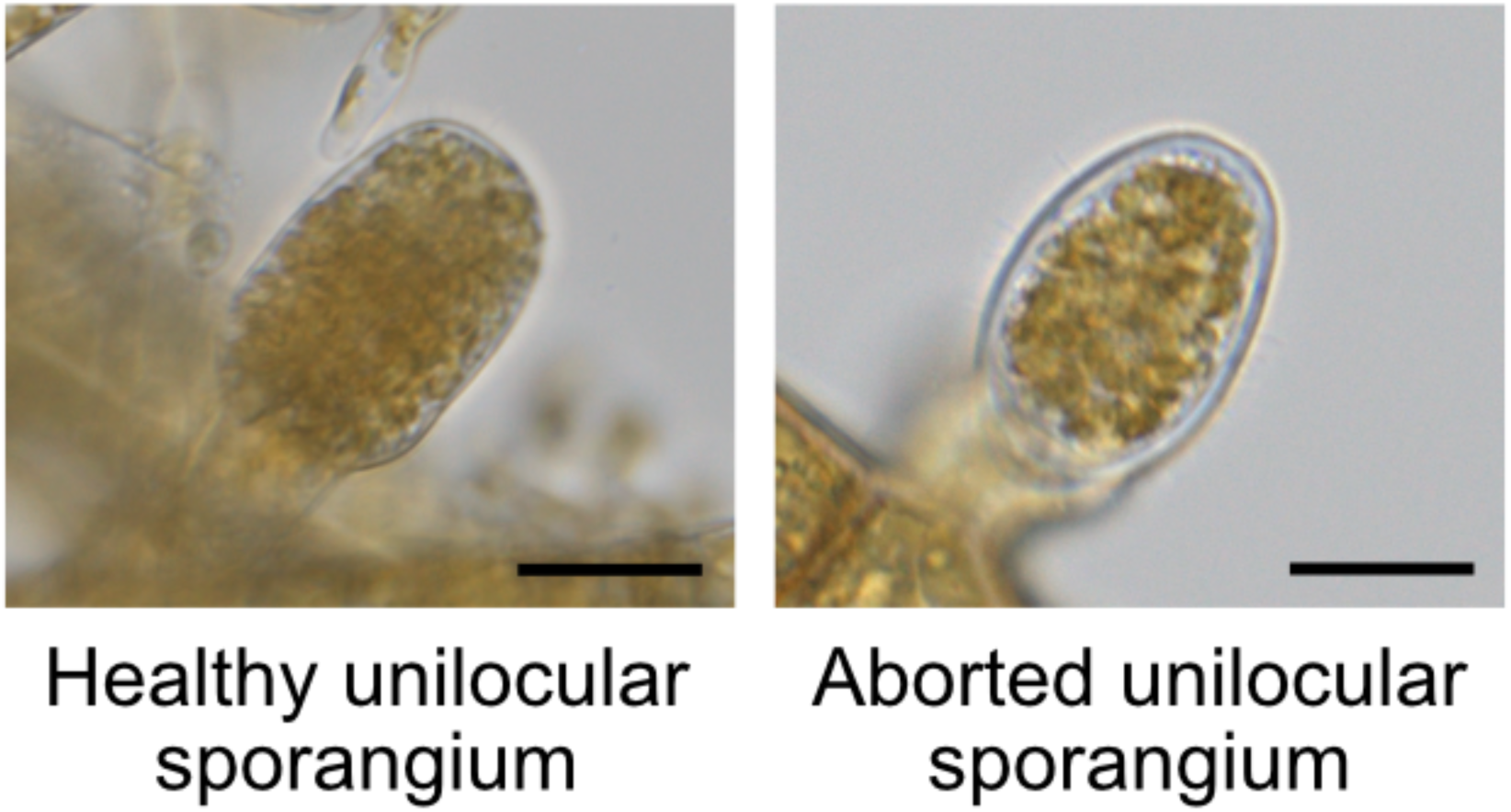
Representative images of healthy and aborted unilocular sporangia observed in WT and mutant strains. Scale bar = 25 μm.

**Figure S4.**
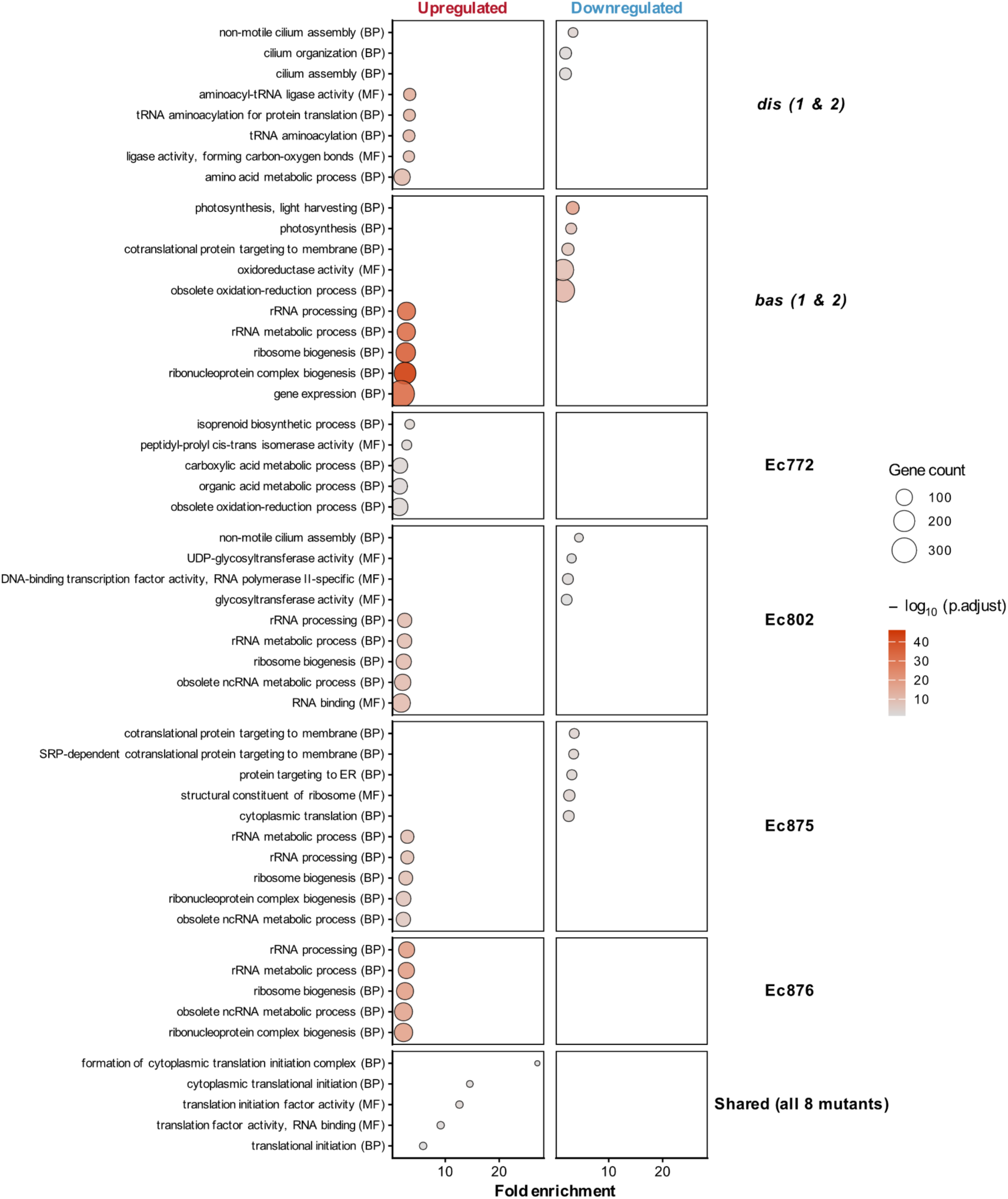
GO enrichment in mutant DEGs and common DEGs. Significantly enriched GO terms (biological processes, BP and molecular functions, MF) for up- and downregulated genes in mutant strains and for DEGs shared among all strains.

**Figure S5.**
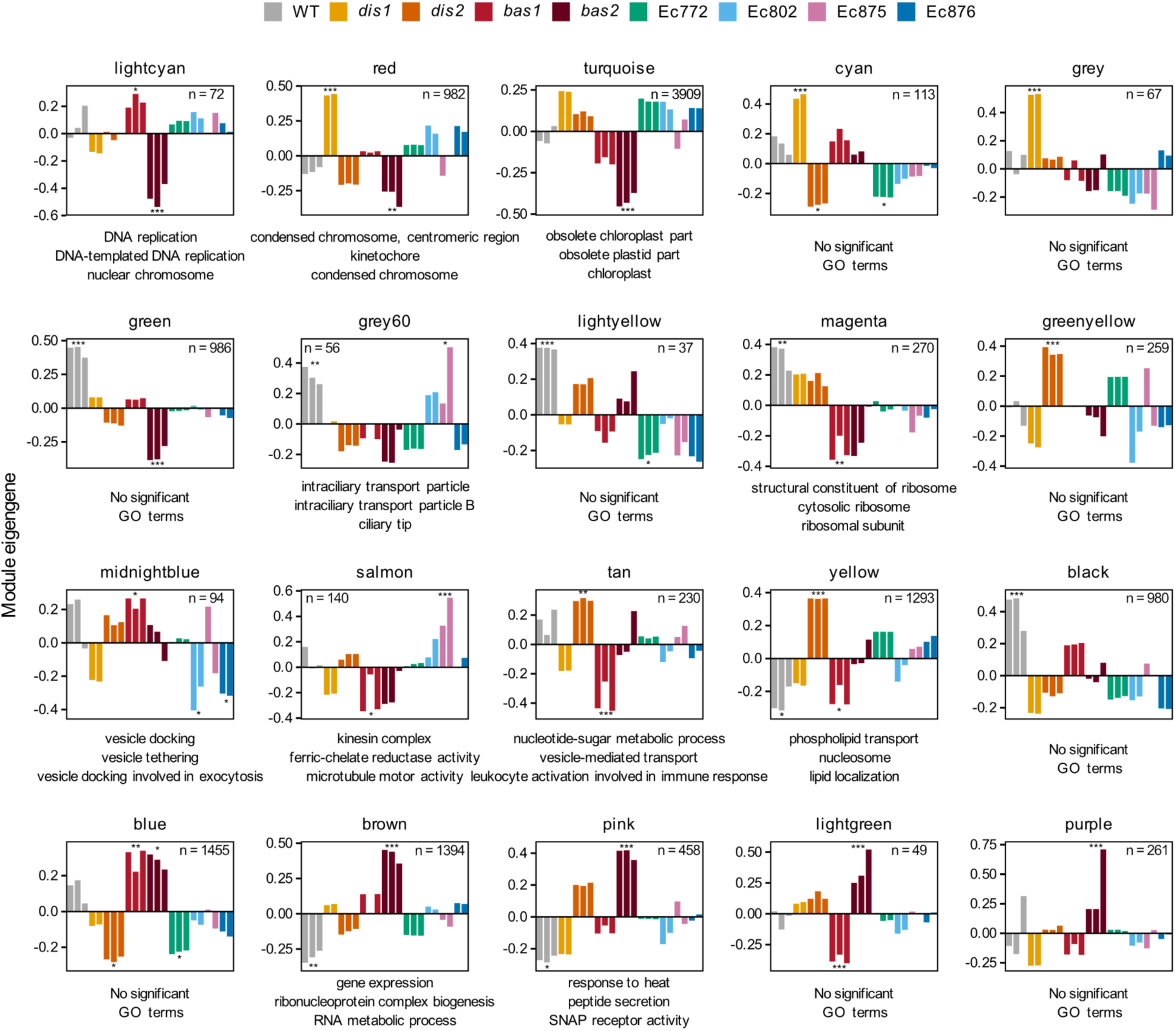
Module eigengene values and GO enrichments. Module eigengene values across individual samples for all the modules. n indicates the number of genes in each module. Significantly associated strains are indicated by the stars. Significantly enriched GO terms, where present, are indicated below each plot.

